# Training-free augmentation for 100% physical validity

**DOI:** 10.64898/2026.12.28.774136

**Authors:** Yue Guan, Nanxi Liu, Yusong Feng, Jiaxing Chen

**Affiliations:** Biomedical Sciences, Tulane University, New Orleans, USA; Hong Kong Baptist University, Kowloon Tong, Hong Kong, China; Department of Life Sciences, Beijing Normal–Hong Kong Baptist University, Zhuhai, China; Faculty of Engineering, The Chinese University of Hong Kong, Hong Kong, China; Guangdong Provincial/Zhuhai Key Laboratory IRADS, Beijing Normal–Hong Kong Baptist University, Zhuhai, China

**Author notes:** Corresponding author: Jiaxing Chen.

## Abstract

Co-folding models now place biomolecular complexes close to their experimental structures, and leave the local physics unresolved: atoms of different chains occupy the same space, stereocentres are built inverted, and ligand geometry is distorted. Such a structure has to be repaired before it can be minimised into a molecular dynamics run or entered into a free-energy calculation, and its interface reads as an artefact. We formulate physical validity as a feasibility problem. One set of constraints preserves local bond geometry and planarity, while the other imposes lower bounds on interatomic distances and signed volumes at stereocentres. Our method, duet, uses alternating reflections to search for structures that satisfy both sets. It corrects the clean prediction once per step late in reverse diffusion, using a single particle and requiring no retraining, extra network evaluations or changes to the model’s source. Across five benchmarks and 293 targets, Boltz-2 as shipped leaves half of PoseBusters Complex, two thirds to three quarters of two protein–nucleic sets, and twenty-seven of twenty-eight antibody–antigen targets with no valid prediction among five. duet is valid on every target of all five, at 1.28× the cost of a plain run, with every bounded accuracy column within 0.001 of the unsteered model but one, which is within 0.003.

## 1 Introduction

Co-folding models predict the joint structure of a protein and its partners (other chains, nucleic acids, ligands, ions) from sequence and chemistry alone. AlphaFold3 [1], Boltz-1 and Boltz-2 [2, 3] and Chai-1 [4] place complexes close enough to the experimental structure that they are now used where an experimental structure would once have been required: to seed docking, to judge an interface, to propose a binding mode. The global geometry is, in practice, solved.

The local physics is where the work remains. In predictions from an unsteered model, heavy atoms belonging to different chains routinely sit closer than the sum of their van der Waals radii, often far closer; ligand stereocentres are built with the wrong handedness; aromatic rings buckle. On the multi-chain half of the PoseBusters benchmark [5], under the criterion defined in Section 2.6, half of Boltz-2’s targets have no prediction among five that is free of both defect classes; on an antibody–antigen set twenty-seven of twenty-eight have none, and on two protein–nucleic sets two thirds to three quarters have none. The individual violations are severe: inter-chain pairs at separations as small as 0.25 Å (two heavy atoms occupying one point) and ligands whose nine stereocentres are inverted together, so that the molecule delivered is the enantiomer of the molecule requested.

### Both defects have to be gone before the structure is used

A steric overlap and an inverted stereocentre are different failures with one consequence: the structure cannot be handed to the next tool. Two chains threaded through one another cannot be minimised, cannot initialise molecular dynamics or a free-energy perturbation calculation, and cannot be read as an interface. A ligand built as its own enantiomer is a different molecule from the one the experiment is about, and every quantity computed from it (a binding mode, an affinity, a selectivity) belongs to that other molecule.

The standing expectation is that a preparation pipeline relaxes a prediction before use. We put predicted structures through such a pipeline (parameterisation, explicit solvation, and energy minimisation, free and positionally restrained) and re-read the *unchanged* validity criterion on the minimised coordinates. That measures what the step costs and how far it reaches. It demands a parameterisation that is frequently unavailable: two thirds of the PoseBusters Complex ligands resist charging at the AM1-BCC level, so on those targets the pipeline never starts. It costs accuracy wherever it does start: the minimisation displaces every structure by about 0.7 Å and gives up 0.05 in lDDT, with the same toll on a structure that arrived clean as on one carrying an Ångström of interpenetration. And it leaves stereochemistry as it found it, with 41 of 42 inverted centres surviving and three worsening. Inverting a centre passes through a planar transition state that a downhill method never climbs, and a force field holds no term that resolves the difference: the wrong epimer carries the right bond lengths and the right angles and simulates perfectly well, as a different molecule.

A prediction that arrives valid in both respects therefore retires a step that is expensive, lossy, frequently unavailable, and in one respect beyond reach. duet carries both halves of validity in one operator and one iteration.

### Where the field stands

Three lines of work address this. The first is the post-hoc relaxation just described. The second is *steering* during sampling: Boltz-1x and Boltz-2x add Feynman–Kac resampling over several particles together with gradient guidance from a potential [9, 3], reaching high validity at roughly twice the cost of a plain run in our measurements, with the resampling exhausting an 80 GB accelerator on the larger targets. The third learns compatibility with a projection: Chen *et al*. merge all constraints into a single penalty 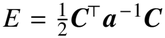, solve it by one Gauss–Seidel sweep through a Schur complement, and fine-tune the backbone model around the resulting operator [6], at eight H100 GPUs for about two weeks; their own tables report the enforcement costing ligand-RMSD and interface-lDDT accuracy, and their inference-only ablation trading complex lDDT for validity. Closest in spirit to the present work, Ishitani and Moriwaki apply stereochemical restraints across the reverse-diffusion steps with no retraining, within the ligand’s own stereochemistry [8].

### Physical validity as feasibility

Separating two chains at a clash can stretch a bond, and restoring the bond can bring the chains back into contact. We therefore ask whether a single set of coordinates can satisfy both requirements. This is a feasibility problem [10] over two sets, A for local geometry and B for one-sided bounds.

The key to this division is the treatment of chirality. The configuration of a stereocentre is determined by the sign of a volume. Once the required sign is specified, the constraint is a lower bound, just like the minimum distance between two atoms. We can therefore correct inverted stereocentres and steric clashes together, then assess how well the resulting structure preserves local geometry. To search for a structure in *A* ∩ ℬ, we draw on reflection methods for non-convex feasibility [11, 12, 13] (Figure 1b).

**Figure 1:**
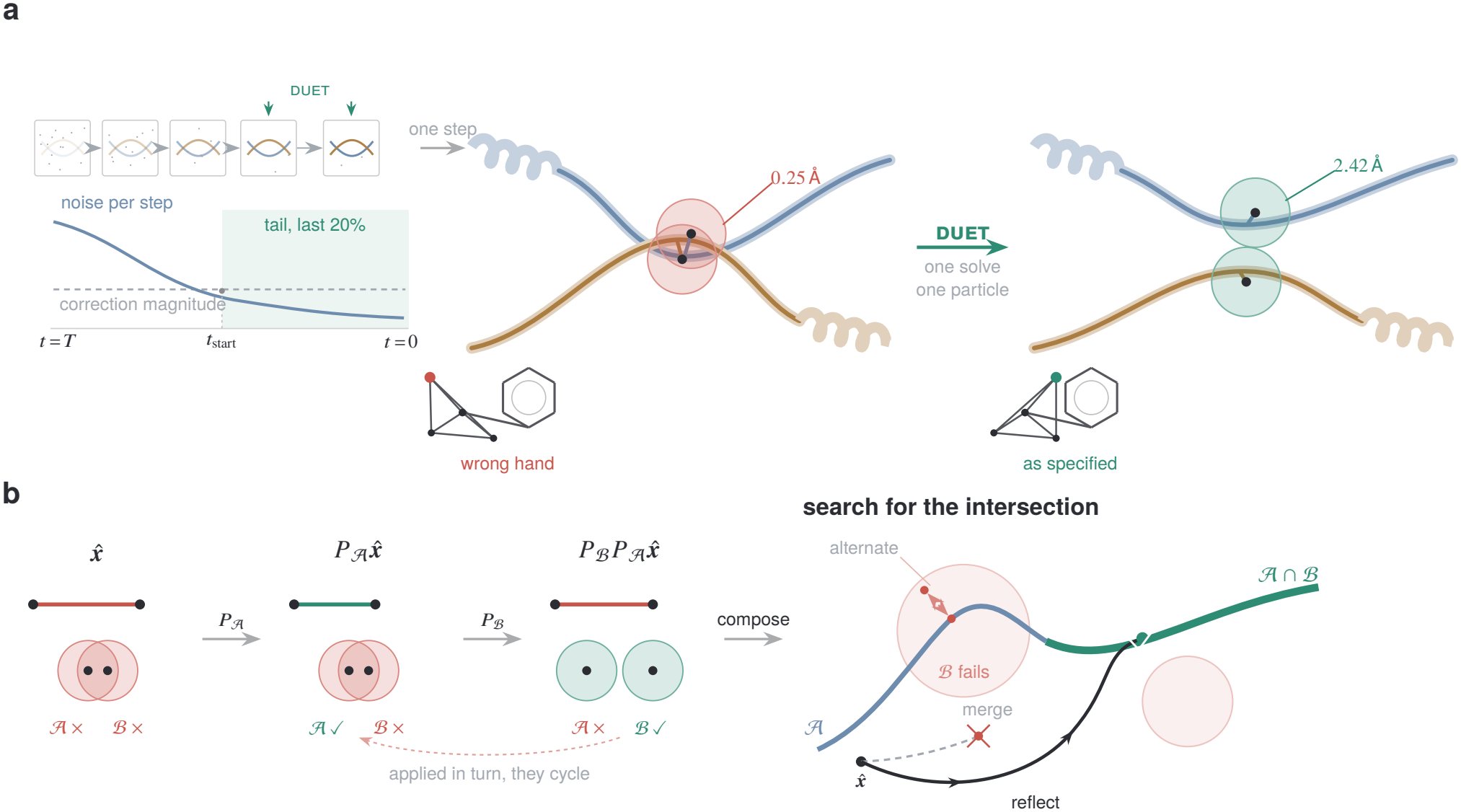
duet. **(a)** Left: the noise the sampler injects per step decays along the trajectory while the size of the correction does not, and past their crossing at *t*_*s*tart_ a correction survives to the next step instead of being overwritten. That is the tail, and it is where the operator runs: once per step, on a single particle, with no network weights changed and the denoiser called exactly as often as in an unsteered run. Right, one such step: two chains occupying one another’s space, and a ligand stereocentre built with the wrong configuration, are returned with the interface opened and the configuration restored. The separations are those measured on 7ZZW_KKW, where the deepest inter-chain pair moves from 0.25 to 2.42 Å. **(b)** A bond length constrains the structure to *A*, while a minimum inter-chain distance constrains it to *B*. Restoring the bond can undo the separation of the chains. In the schematic on the right, the curve represents *A* and the shaded discs mark violations of *B*. The merged objective stalls and alternating projections cycle in this example, while the reflected trajectory reaches the intersection in green.

### Contributions

We present duet, named for the two constraint sets, which are played together. Our contributions are:

1. **A formulation**. We separate constraints on local geometry from one-sided bounds and express both chirality and steric violations in units of distance (Sections 2.1–2.3).
2. **An operator that attaches to an existing sampler**. duet runs inside the reverse diffusion of an unmodified model, once per step in the churn-free tail, on a single particle, with no retraining and no additional network evaluation (Section 2.5).
3. **A downstream audit**. duet’s predictions enter a standard explicit-solvent preparation with no repair step, and the stereochemistry it corrects is corrected nowhere else in that pipeline (Section 2.6).
4. **A measurement**. On five benchmarks and 293 targets of protein–ligand complexes, protein assemblies, antibody–antigen, protein–DNA and protein–RNA, duet is valid on every target, where Boltz-2 as shipped is valid on 0.036 to 0.694 of them, at 1.28× a plain run and with no bounded accuracy column moving against it by more than 0.003 (Section 3).

## 2 Methods

### 2.1 Physical validity as a feasibility problem

For a complex with *N* heavy atoms, we seek coordinates ***x*** ∈ ℝ^3*N*^ in *A* ∩ ℬ. The two sets group the geometric constraints used in physical validity tests [6, 3, 7] by the type of correction they require.

#### Local geometry

Bond lengths (1–2 distances) and distances across bond angles (1–3 distances) must lie within prescribed intervals. Aromatic rings and the six atoms around a double bond must be planar. We write

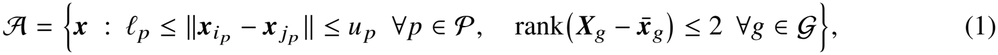

where *P* indexes the 1–2 and 1–3 pairs with bounds [*ℓ*_*p*_, *u* _*p*_]. For each planar group *g* ∈ *G*, ***X***_*g*_ contains its atomic coordinates and 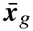 denotes their centroid.

#### One-sided bounds

We impose a minimum separation on eligible non-bonded pairs *S* and a sign condition at stereocentres *Q*,

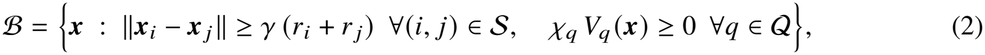

where *r*_*i*_ is the van der Waals radius of atom *i*, *χ*_*q*_ ∈ {±1} specifies the required handedness, and

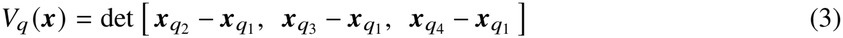

is six times the signed volume of the tetrahedron formed by the four substituents. We use *γ* = 0.75 during sampling. Evaluation thresholds are specified separately in Section 2.6.

### 2.2 Projection onto local chemical constraints

For ligands we use the distance bounds supplied to the model during featurisation. For polymers we infer bonds from the predicted coordinates using a 1.95 Å cutoff. We allow 1–2 and 1–3 distances to vary by 1% and 3%, respectively, around their input values so that local geometry can adjust as clashes resolve.

We approximate the projection *P*_*A*_ by iteratively correcting individual constraints. For a distance outside its interval, we move the two atoms equally along their line of centres to the nearest endpoint. For a planar group, we project the atoms onto their least-squares plane. Each sweep averages the corrections at atoms shared by several constraints. We use 20 sweeps with Chebyshev acceleration [16, 17].

### 2.3 Projection onto steric and chiral constraints

#### Steric bounds

We consider inter-chain pairs and non-bonded pairs within each ligand. We exclude single-atom chains to avoid treating metal coordination as a clash. When inferring polymer bonds, we exclude pairs designated for steric correction, since a severe overlap can fall within the bond cutoff. Conversely, any cross-chain bond specified in *A* and its implied 1–3 pairs are excluded from *S*.

For each violating pair, we separate the atoms equally along their line of centres to a target distance of *γ*(*r*_*i*_ + *r* _*j*_) + *m*. The margin *m* = 0.03 Å allows for partial reversal of the correction by *P*_*A*_.

#### Chirality

An inverted stereocentre must pass through a planar configuration to change handedness. This can temporarily distort local bond geometry. We therefore correct chirality in *P_B_*, separately from the 1–3 distances restored by *P_A_*. Linearising the signed volume gives the displacement along *χ*_*q*_∇*V*_*q*_ needed to reach the boundary,

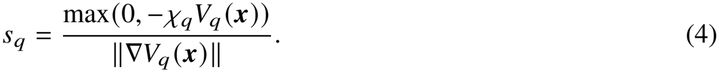

This first-order estimate has units of length, so we can apply the same margin *m* and sum chirality shortfalls with steric overlap depths.

### 2.4 Reflection-based feasibility search

The two corrections can undo each other (Figure 1b). A combined penalty can be stationary when the corrections balance, and alternating projections can cycle between incompatible configurations. A reflection continues past the projected point by the same displacement. This lets the search explore configurations beyond those visited by alternating projections.

We define *R*_*A*_ = 2*P*_*A*_ − *I* and *R*_*ℬ*_ = 2*P*_*ℬ*_ − *I* using the approximate projections above. Starting from the input ***x***_0_, we use a variant of relaxed averaged alternating reflections (RAAR) [11, 12],

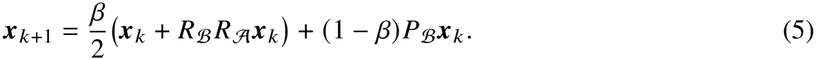

*T*o see how the two corrections interact, consider the Douglas–Rachford step obtained at *β* = 1. Expanding the reflections gives

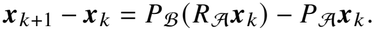

*T*he search thus moves by the discrepancy between two structures, one corrected for local geometry and the other corrected for steric contacts and chirality after reflection across A. With exact projections, a zero discrepancy would place their common point in *A* ∩ *ℬ*.

In duet we relax this step towards *P*_*ℬ*_***x***_*k*_ to favour clearance and the required handedness. We use *β* = 0.87 and 40 iterations by default. With relaxation and approximate projections, we assess the candidate structures *P*_*A*_***x***_*k*_ directly for constraint violations.

#### Solution selection

The sets are non-convex and the search may end without a feasible solution. We initialise the solution with the input and replace it whenever a candidate reduces the sum of overlap depths and chirality shortfalls (4), measured without the margin, and satisfies

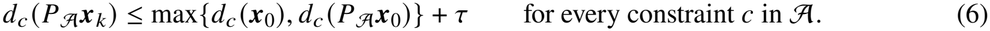

Here *d*_*c*_ is the deviation from constraint *c* and *τ* = 0.05 Å. The two reference values account for initial strain and residual error after a finite number of projection sweeps. A feasible input is unchanged.

### 2.5 Integration with diffusion sampling

At each step in the final 20% of reverse diffusion, we correct the denoiser’s clean prediction once,

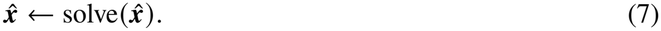

In this part of the trajectory the sampler no longer injects additional noise that could overwhelm the correction (Figure 1a). We use the sampler’s existing guidance interface with one particle and no resampling. The model weights, source code and number of denoiser evaluations are unchanged. Appendix A gives implementation details.

### 2.6 Evaluation protocol

#### Validity

Our primary criterion requires correct chirality and no inter-chain distance below 0.725 (*r*_*i*_ + *r*_*j*_). We also evaluate the criterion in the appendix of [6], the Boltz evaluation script’s criterion used by [7], and the clash test alone. We apply the same checker to all methods within each comparison and identify the criterion alongside each result. Absolute rates can differ from published values even on the same targets [6].

We report *oracle over five samples* as in [6, 7]. A target is valid if at least one of its five predictions passes. Missing predictions count as invalid.

#### Calibration on deposited structures

At *γ* = 0.75, inter-chain clashes were flagged in 16 of 63 deposited protein–nucleic acid structures. All flagged pairs were hydrogen bonds. For these benchmarks we therefore use *γ* = 0.725 and reduce the minimum distance by 0.25 Å for pairs in which both atoms are N, O, S or F. We chose this allowance so that all 63 deposited structures pass and report the test without the allowance alongside it.

#### Accuracy

We report the best of five samples for each metric on the common set of targets for which every method produced structures. Metrics include lDDT [18], interface lDDT over inter-chain reference pairs, lDDT-PLI, DockQ [19, 20] and the fraction of targets with ligand RMSD below 2 Å. For protein–nucleic acid complexes, interface lDDT and DockQ measure contacts between polymer types. We report the DNA duplex separately. The released tables also give averages over individual structures.

#### The downstream probe

We protonate the predicted structures, match force-field templates, add explicit solvent and neutralise the system in OpenMM [21]. We then run 5000 steps of energy minimisation under two conditions, unrestrained and with harmonic restraints of 10 kcal mol^−1^ Å^−2^ on the predicted heavy atoms. We evaluate the minimised coordinates in the original mmCIF files using the same validity and accuracy metrics as before minimisation. We record structures that cannot be parameterised as absent (Section 3.6).

## 3 Results

We compared unsteered Boltz-2, its built-in steering method (Boltz-2x) and duet on five benchmarks. PoseBusters Complex comprised 166 complexes from the multi-chain subset of PoseBusters Benchmark V2 [5]. For CASP15, the AlphaFold3 antibody–antigen set (AF3-AB), dsDNA–Protein and RNA–Protein, we used the sets assembled by Chen *et al*. [6]. We requested five predictions per target from each method. The three methods used the same inputs, including MSAs, cached ligand conformers and random seed, so we could pair predictions by target and sample index.

### 3.1 Physical validity of unsteered predictions

Boltz-2 produced no valid prediction among five for twenty-seven of twenty-eight AF3-AB targets, about half of PoseBusters Complex and two thirds to three quarters of the targets on the two protein–nucleic acid benchmarks (Table 1). Validity was highest on CASP15, which consists mainly of proteins with one or two chains. Eleven of thirty-six CASP15 targets had no valid prediction.

**Table 1:** Physical validity and inter-chain overlap. The validity column gives the fraction of targets with at least one prediction among five that had no inverted stereocentre and no inter-chain pair closer than 0.725 (*r*_*i*_ + *r* _*j*_). We used this unrelaxed threshold on all five benchmarks. Missing predictions count as invalid. For the overlap columns, we selected the prediction with the least inter-chain overlap for each target. We report the fraction of targets with a clash, the sum of all overlap depths, the largest overlap for any pair and the number of targets with an overlap above half an Ångström. These columns exclude targets with no prediction, including the nine PoseBusters Complex targets for which Boltz-2x produced no structure.

|  |  | valid | inter-chain overlap, selected structure |  |  |  |
| benchmark | method | oracle@5 | clashing | sum (Å) | deepest | > 0.5 Å |
|---|---|---|---|---|---|---|
| PoseBusters Complex | Boltz-2 | 0.506 | 65/166 | 14.83 | 0.850 | 9 |
| 166 complexes | Boltz-2x | 0.946 | 0/157 | 0.00 | 0.000 | 0 |
|  | **DUET** | **1.000** | 0/166 | 0.00 | 0.000 | 0 |
| CASP15 | Boltz-2 | 0.694 | 11/36 | 2.95 | 0.499 | 0 |
| 36 targets | Boltz-2x | 1.000 | 0/36 | 0.00 | 0.000 | 0 |
|  | **DUET** | **1.000** | 0/36 | 0.00 | 0.000 | 0 |
| AF3-AB | Boltz-2 | 0.036 | 27/28 | 12.44 | 1.203 | 8 |
| 28 targets | Boltz-2x | 1.000 | 0/28 | 0.00 | 0.000 | 0 |
|  | **DUET** | **1.000** | 0/28 | 0.00 | 0.000 | 0 |
| dsDNA–Protein | Boltz-2 | 0.289 | 27/38 | 11.01 | 1.127 | 8 |
| 38 targets | Boltz-2x | 1.000 | 0/38 | 0.00 | 0.000 | 0 |
|  | **DUET** | **1.000** | 0/38 | 0.00 | 0.000 | 0 |
| RNA–Protein | Boltz-2 | 0.280 | 18/25 | 11.20 | 1.029 | 13 |
| 25 targets | Boltz-2x | 1.000 | 0/25 | 0.00 | 0.000 | 0 |
|  | **DUET** | **1.000** | 0/25 | 0.00 | 0.000 | 0 |

Of the 1465 Boltz-2 predictions, 1012 contained an inter-chain clash. The largest overlap was 2.26 Å, with only a quarter of an Ångström between the two heavy atoms (Figure 2). Selecting the prediction with the least inter-chain overlap for each target still left clashes in 148 of 293 targets. In 38 of these, at least one pair fell more than half an Ångström short of the distance threshold.

**Figure 2:**
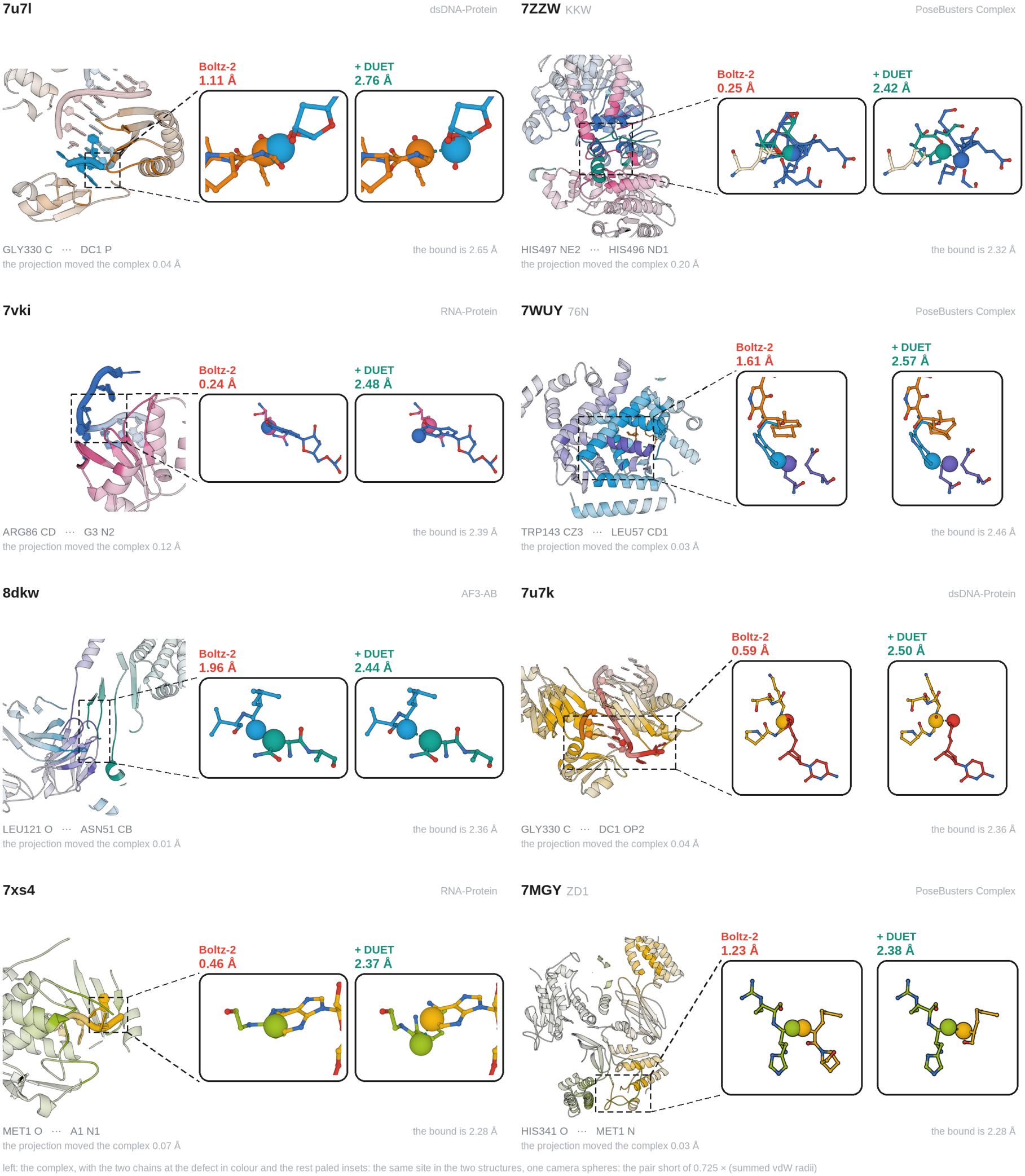
Eight inter-chain contacts before and after one application of duet. Each panel shows one target. The overview on the left highlights the pocket in colour and marks the contact with a dashed box. The insets show the same diffusion draw from the same viewpoint before (left) and after (right) correction. Spheres mark the atoms initially closer than 0.725 (*r*_*i*_+*r*_*j*_). Their separation is given above each inset. Across the eight examples from four benchmarks, the RMSD over all heavy atoms ranged from 0.01 to 0.20 Å. The contacts involve two histidine nitrogens (7ZZW), arginine and guanine (7vki), two carbon atoms (7WUY), the protein backbone and a DNA phosphate (7u7l, 7u7k), a backbone oxygen and either adenine (7xs4) or a chain terminus (7MGY), and the antibody–antigen interface (8dkw).

### 3.2 Validity by target and by sample

duet produced at least one valid prediction for every target on all five benchmarks. On AF3-AB, dsDNA–Protein and RNA–Protein, the three benchmarks with the lowest Boltz-2 validity, all 455 individual duet predictions were valid.

Across the four smaller benchmarks, none of the 635 duet predictions contained an inter-chain clash.On PoseBusters Complex, four of 830 predictions contained a clash, with a total overlap of 0.55 Å.

Boltz-2x produced a valid prediction for every target on CASP15, AF3-AB, dsDNA–Protein and RNA–Protein. On PoseBusters Complex, Boltz-2x ran out of memory on an 80 GB accelerator for nine targets. Counting these missing predictions as invalid gave a validity rate of 0.946.

### 3.3 Accuracy relative to deposited structures

We compared the best of five predictions for each metric on targets scored for all three methods (Table 2). Across the five benchmarks, scores for duet and Boltz-2 differed by at most 0.001 on all metrics except LDDT-PLI on PoseBusters Complex, where duet scored 0.5155 and Boltz-2 scored 0.5185. The fractions meeting the DockQ and ligand RMSD thresholds agreed to four decimal places wherever reported.

**Table 2:** Accuracy against deposited structures. For each metric, we used the best of five samples per target and included only targets scored for all methods. On the two protein–nucleic acid benchmarks, iLDDT and DockQ cover only pairs of chains of different polymer types. Because ligand RMSD was bimodal, we report the fraction of targets with ligand RMSD below 2 Å.

| benchmark | method | LDDT | iLDDT | DockQ | DockQ>0.23 | LDDT-PLI | LRMSD<2 |
|---|---|---|---|---|---|---|---|
| PoseBusters Complex | Boltz-2 | 0.9272 | 0.6069 | 0.5979 | 0.6943 | 0.5185 | 0.4873 |
|  | Boltz-2x | 0.9274 | 0.6044 | 0.5999 | 0.7006 | 0.5081 | 0.4747 |
|  | **DUET** | 0.9271 | 0.6069 | 0.5979 | 0.6943 | 0.5155 | 0.4873 |
| CASP15 | Boltz-2 | 0.7456 | 0.5486 | 0.4875 | 0.6818 | – | – |
|  | Boltz-2x | 0.7453 | 0.5644 | 0.5207 | 0.7273 | – | – |
|  | **DUET** | 0.7456 | 0.5487 | 0.4873 | 0.6818 | – | – |
| AF3-AB | Boltz-2 | 0.8664 | 0.7637 | 0.6162 | 0.8571 | – | – |
|  | Boltz-2x | 0.8671 | 0.7731 | 0.6371 | 0.9643 | – | – |
|  | **DUET** | 0.8663 | 0.7636 | 0.6171 | 0.8571 | – | – |
| dsDNA–Protein | Boltz-2 | 0.9458 | 0.9058 | 0.8970 | 1.0000 | – | – |
|  | Boltz-2x | 0.9464 | 0.9088 | 0.8990 | 1.0000 | – | – |
|  | **DUET** | 0.9459 | 0.9060 | 0.8968 | 1.0000 | – | – |
| RNA–Protein | Boltz-2 | 0.9170 | 0.7600 | 0.7748 | 0.8800 | – | – |
|  | Boltz-2x | 0.9140 | 0.7631 | 0.7792 | 0.8800 | – | – |
|  | **DUET** | 0.9171 | 0.7609 | 0.7747 | 0.8800 | – | – |

To check whether gains on some targets offset losses on others, we compared DockQ scores for individual targets. Scores differed between duet and Boltz-2 for 1 of 157 targets on PoseBusters Complex and 5 of 28 on AF3-AB. The standard deviations of the paired differences were 0.0007 and 0.0048, respectively.

### 3.4 Changes in accuracy and coordinates after steering

For targets where only the steered methods produced valid predictions, we measured changes in accuracy relative to Boltz-2 (Table 3). Across the six combinations of benchmark and metric, the standard deviation of these changes was seven to sixty times as large for Boltz-2x as for duet. Absolute changes exceeded 0.05 on twenty targets for Boltz-2x and one for duet. The maximum absolute change was 0.363 for Boltz-2x and 0.026 for duet in DockQ, and 0.592 and 0.063 in LDDT-PLI.

**Table 3:**
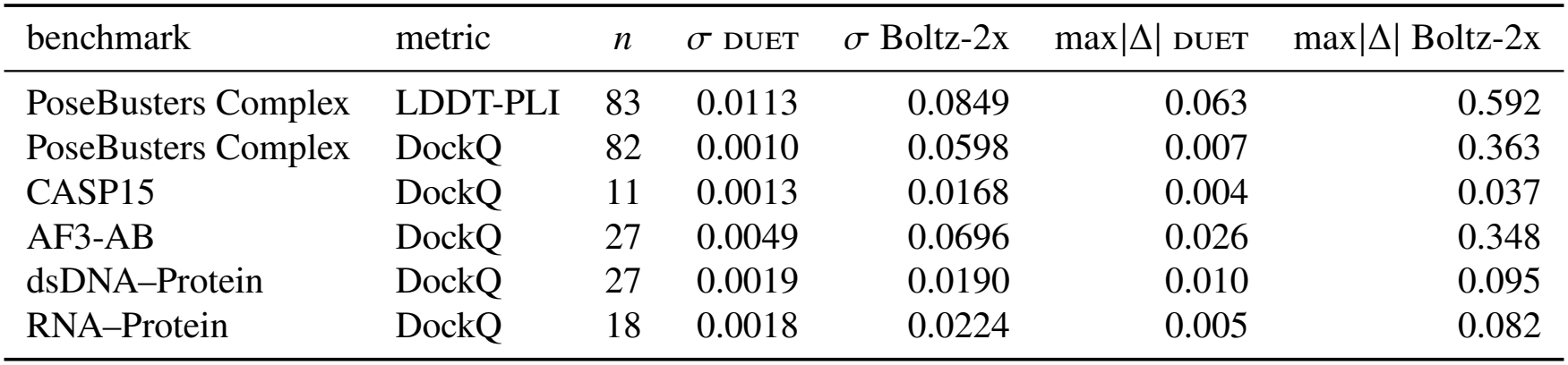
Changes in accuracy relative to Boltz-2. We included targets for which Boltz-2 produced no valid prediction and both steered methods produced a valid prediction. For each metric, *σ* is the standard deviation of the paired changes across targets. The last two columns give the largest absolute change for each method. The text reports how often the absolute change exceeded 0.05.

| benchmark | metric | *n* | *σ* DUET | *σ* Boltz-2x | max\|Δ\| DUET | max\|Δ\| Boltz-2x |
|---|---|---|---|---|---|---|
| PoseBusters Complex | LDDT-PLI | 83 | 0.0113 | 0.0849 | 0.063 | 0.592 |
| PoseBusters Complex | DockQ | 82 | 0.0010 | 0.0598 | 0.007 | 0.363 |
| CASP15 | DockQ | 11 | 0.0013 | 0.0168 | 0.004 | 0.037 |
| AF3-AB | DockQ | 27 | 0.0049 | 0.0696 | 0.026 | 0.348 |
| dsDNA–Protein | DockQ | 27 | 0.0019 | 0.0190 | 0.010 | 0.095 |
| RNA–Protein | DockQ | 18 | 0.0018 | 0.0224 | 0.005 | 0.082 |

Of the twenty deposited targets, we excluded 8dkx from the coordinate comparisons and figures because the trajectories diverged. Figure 3 shows six examples.

**Figure 3:**
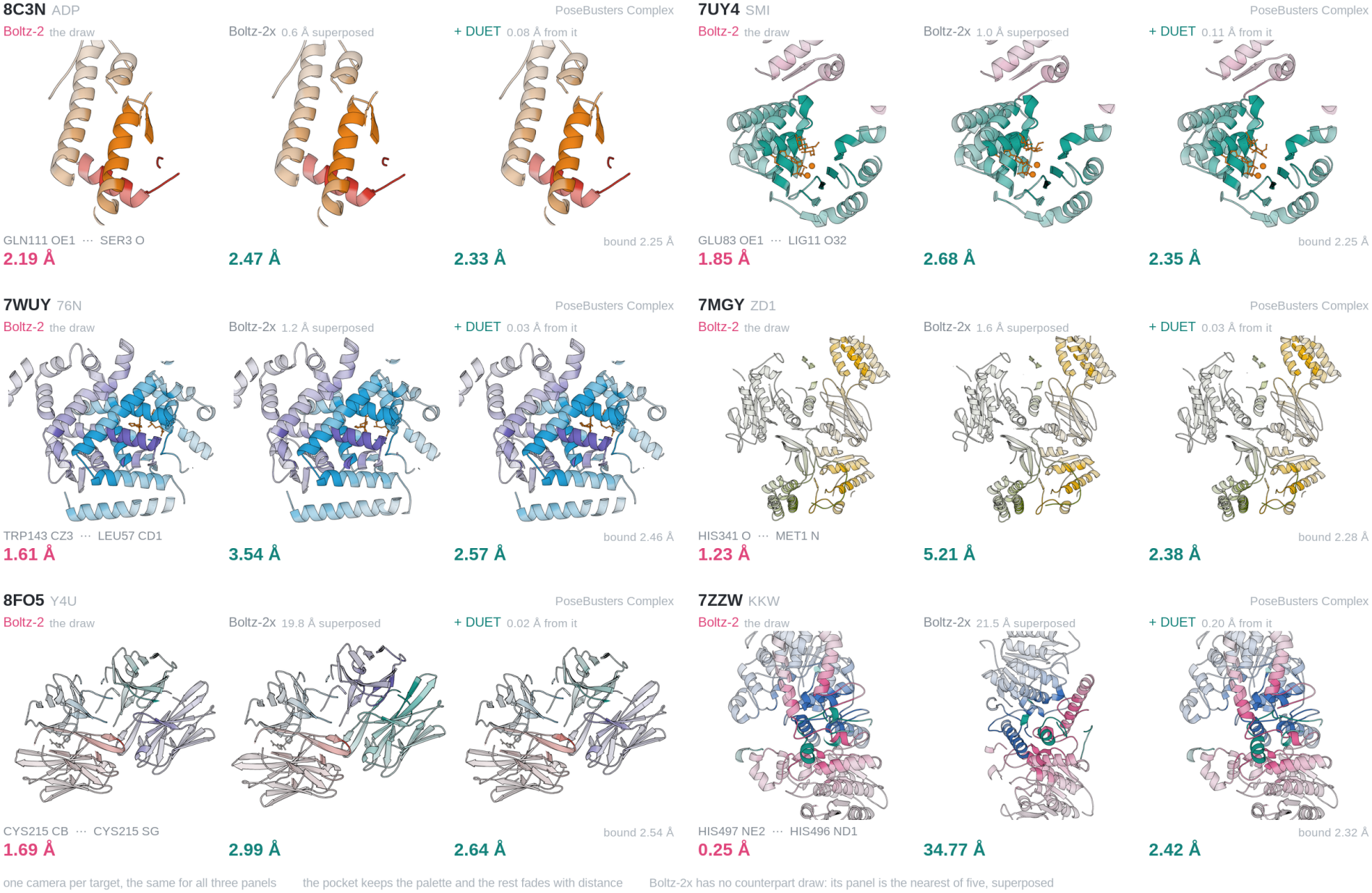
Predicted binding sites for six targets. For each target, the Boltz-2, Boltz-2x and duet panels show the same site from the same viewpoint. The RMSD between paired Boltz-2 and duet predictions ranged from 0.02 to 0.20 Å. For Boltz-2x, we show the closest of five samples after superposition on the Boltz-2 prediction. The values below the panels give the separation of the pair involved in the original clash.

With one particle, each duet prediction could be paired with its unsteered draw. Across 95 pairs, heavy-atom RMSD before superposition had a median of 0.04 Å and a maximum of 0.92 Å. Superposition changed RMSD by less than 0.01 Å, indicating little rigid-body motion.

Boltz-2x resamples three particles using a physical reward, so we matched each of 55 draws to the nearest unsteered sample. The minimum RMSD was 10.3 Å before superposition. After superposition, RMSDs ranged from 0.6 to 25.2 Å.

### 3.5 Computational cost

In a single job on the same accelerator, duet and Boltz-2x cost 1.28× and 2.08× as much as unsteered Boltz-2, respectively. The additional cost of duet came from the projection solver, which required no extra particles or network evaluations.

On CASP15, all three methods ran in one job. Both steered methods reused the MSA cache built during the Boltz-2 run, so we compared their costs directly. Boltz-2x cost 1.87× as much as duet on this benchmark.

### 3.6 Effect of energy minimisation on clashes and chirality

We assessed whether energy minimisation resolved the same defects as correction during sampling. We submitted 2060 predictions to an OpenMM [21] protocol comprising parameterisation, explicit solvation and 5000 steps of minimisation, either without restraints or with restraints of 10 kcal mol^−1^ Å^−2^ on the predicted heavy atoms. We replaced the coordinates in the original files with the minimised coordinates and reapplied the same validity criterion.

Of 405 Boltz-2 structures flagged for inter-chain clashes, 280 passed the clash test after minimisation. In the remaining 125, the only flagged contacts were covalent disulfide bonds between chains. No non-bonded clashes remained.

Minimisation corrected the stereochemistry in one of the 42 Boltz-2 structures with an inverted stereocentre. In three structures the stereochemical errors worsened. Separating overlapping atoms can lower the energy locally. Correcting an inversion requires passage through a planar configuration, and the force field used here has no term that distinguishes the intended epimer. Figure 4 shows a prediction with both defects.

**Figure 4:**
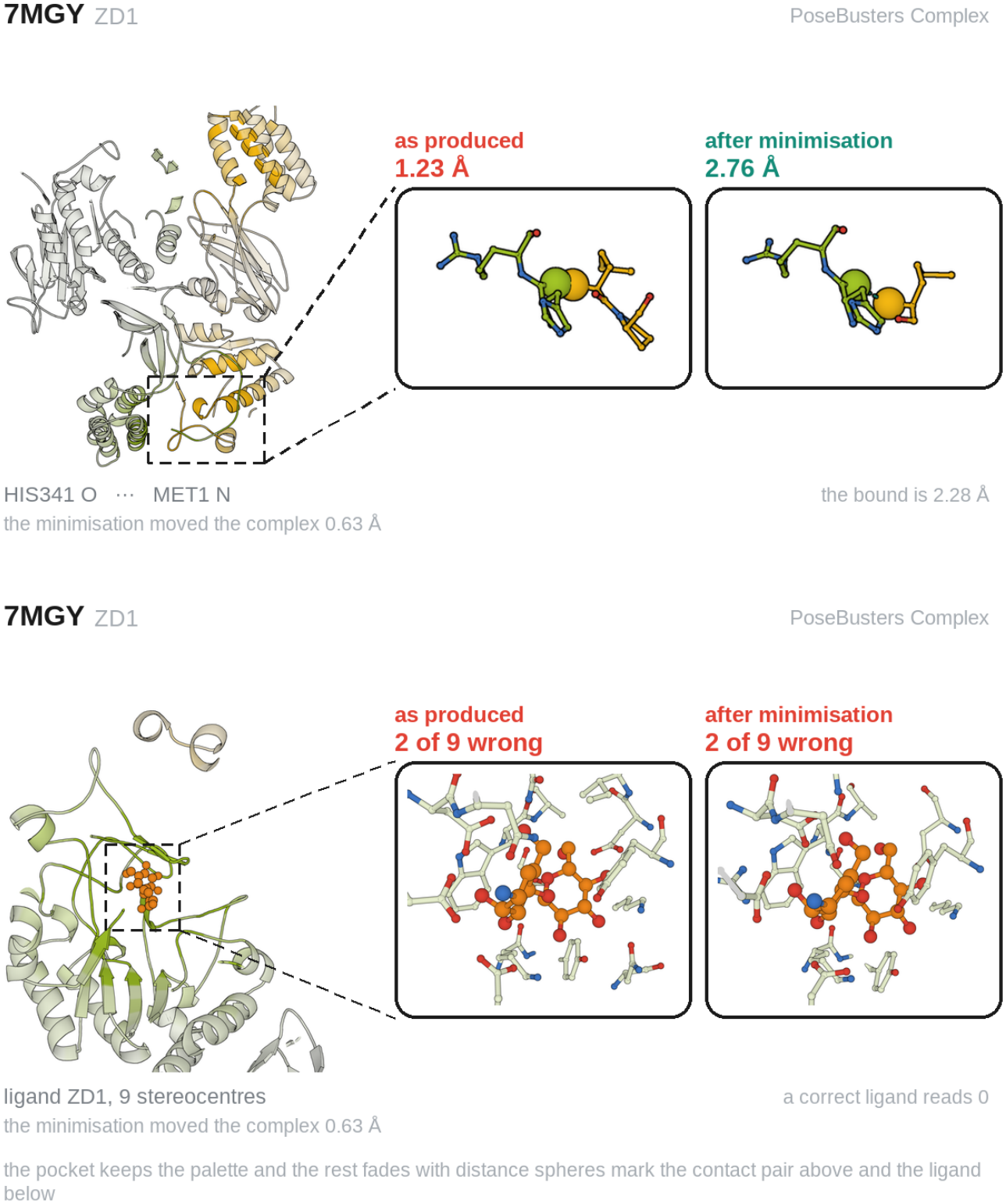
Restrained minimisation of a Boltz-2 prediction of 7MGY. We selected this prediction because it contained both types of defect. As in Figure 2, a dashed box marks the site shown in the insets before and after minimisation. In the top row, the inter-chain separation increased past 0.725 (*r*_*i*_+*r*_*j*_). In the bottom row, both ligand stereocentres remained inverted despite a displacement of 0.63 Å across the complex. We used the same criterion to count violations before and after minimisation.

Across 485 paired structures, minimisation displaced the heavy atoms by about 0.7 Å and reduced lDDT by about 0.05. The changes were similar for structures that initially passed the validity test and those with an Ångström of inter-chain overlap. We could not assign AM1-BCC charges to two thirds of the PoseBusters Complex ligands, so preparation could not proceed for those targets.

## Discussion

### The role of the constraint split

Reflection methods have a long history in feasibility problems, including phase retrieval and divide and concur algorithms [14, 15]. In duet, the choice of sets determines which aspects of the structure can change together. For example, a ligand contributes its bond geometry to *A*, but its internal steric contacts and stereocentres to *B*. This lets the search correct an inversion and an inter-chain clash in the same step. Since the projections are approximate and the sets non-convex, the validity rates reported here are empirical.

### Chirality

The signed volume changes nonlinearly with the coordinates. Dividing its shortfall by the gradient norm gives a local estimate of the displacement required to reach zero volume. This makes it possible to use a common distance margin and scoring rule for both types of violation. The distinction between them remains important downstream. Of the 42 Boltz-2 structures that reached our downstream probe carrying an inverted centre, minimisation repaired one. Inside the sampler the inversions clear in the same solve as the clashes.

### Three routes to a valid structure, and what each asks for

Repair afterwards reaches one defect class and not the other, at a price paid by every structure it touches: about 0.7 Å of displacement and 0.05 in lDDT whether the structure needed repairing or not, and no start at all for the two thirds of PoseBusters Complex ligands that AM1-BCC will not charge. Steering by resampling reaches both classes, at 2.08× a plain run, and returns a different structure, because selecting among particles against a reward is a search and a search answers with the draw it found: none of its draws has a counterpart among the unsteered ones, 10.3 Å away at the nearest. Training the model around a projection reaches both and prices the enforcement in its own accuracy tables, after eight H100s for about two weeks [6]. duet reaches both at 1.28×, on a single particle, with no weight changed and no additional call to the network, and returns the draw it was handed.

### The flat accuracy table is structural

A projection moves the atoms that violate a constraint and leaves the others where they were: over 95 paired draws the median heavy-atom displacement is 0.04 Å with no rigid-body component, and most targets score identically to four decimals because the structure being scored is the same structure. Resampling cannot be local in that way. It selects whole trajectories, so every atom of what it returns comes from a different draw and the pose moves whether or not it needed to: seven to sixty times the spread, and a maximum absolute change of 0.363 in DockQ. The accuracy columns of Table 2 are therefore not a statement about tuning. They are what a local correction looks like when it is read against the model it corrects.

### What carries over

The operator reads coordinates, a bonded graph, van der Waals radii and the declared sign at each stereocentre. None of that belongs to the model that produced the structure, and the attachment point (a list of potentials evaluated on the clean prediction at each reverse step) belongs to the sampler family rather than to any one implementation. The same division is available wherever a generative model has to satisfy hard constraints of two algebraic kinds, and neither the constraints nor the sets have to be these.

Physical validity has been pursued by training for it and by repairing it afterwards. Written down, it asks whether a point lies in the intersection of two sets, and the answer was waiting in a literature that has nothing to do with proteins.

## A Implementation details

### Local geometry

For a distance outside its interval by *δ*, the two atoms each move by *δ/*2. For each planar group we centre the coordinates, set the smallest singular value to zero and restore the centroid. Averaging the resulting displacements at each atom gives a Jacobi sweep. Chebyshev acceleration uses the previous iterate to propagate corrections along the bonded graph. The reference *d*_*c*_ (*P_A_****x***_0_) in Section 2.4 uses the same sweep budget as the search. Computing it separately for each constraint limits the effect of initial strain to the affected part of the structure.

### Shared stereocentres

We connect two stereocentres in a graph if their corrections involve a common atom. We compute a greedy colouring once per topology and process the colours sequentially. Within each colour all updates act on disjoint atoms and can be applied in parallel without averaging their displacements.

### Steric pairs and diffusion samples

Separating a pair can bring other atoms into contact. Every ten iterations we scan the current candidate for additional pairs, merge them with the existing list and recompute the retained structure’s score if the list grows. We determine geometry-dependent quantities independently for each diffusion sample, including the polymer distance bounds, candidate pairs and signs of the predicted volumes. Samples can share the topology and its colouring.

### Sampler interface

The sampler subtracts a weighted guidance vector from the clean prediction. We register a single term with unit weight and set the number of inner updates to one. With ***g***(***x***) = ***x*** −solve(***x***), the update becomes

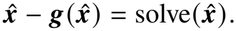

The sampler thus applies the selected correction through its existing guidance interface.

